# TRUB2 coordinates dsRNA pseudouridylation and defense-gene transcription to balance TIR-mediated immune tolerance and activation

**DOI:** 10.64898/2026.12.17.773920

**Authors:** Yezi Xiang, Yang He, Mingjie He, Hongyi Chen, Chang Ye, Zhi Li, Guanqun Wang, Christian Montes, Xing Zhang, Sargis Karapetyan, Kibir Elias, Pei Zhou, Justin W. Walley, Chuan He, Xinnian Dong

## Abstract

Endogenous double-stranded RNA (dsRNA) must be distinguished from pathogen-derived dsRNA to maintain immune homeostasis, but the underlying mechanisms remain unclear. We show that, under basal conditions, the *Arabidopsis* pseudouridine (Ψ) synthase TRUB2 pseudouridylates endogenous dsRNA within mRNAs and prevents autoimmunity. Upon immune induction, TRUB2 is phosphorylated and redirected to transcriptional complexes, where it promotes defense gene expression for immune induction. This switch in TRUB2 function reduces pseudouridylation of endogenous dsRNAs, generating ligands for the Toll/interleukin-1 receptor (TIR) domain-containing immune receptor RLM3. RLM3 preferentially recognizes Ψ-free dsRNA, activating the downstream immune signaling through its conserved catalytic glutamate. Accordingly, *rlm3* suppresses autoimmunity in *trub2* knockout mutants while compromising immune induction. Thus, dynamic pseudouridylation of endogenous dsRNA regulates self-RNA recognition to maintain TIR-mediated immune homeostasis.

## Main Text

Double-stranded RNA (dsRNA) is a potent trigger of innate immunity and is commonly generated during viral replication. In plants, dsRNAs are processed by dicer-like proteins (DCLs) and recognized by argonaute (AGO)-containing silencing complexes to inhibit viral replication and translation (*1–3*). In mammals, dsRNAs are detected by immune sensors, including Toll-like receptors (TLRs) (*4*), retinoic acid-inducible gene I (RIG-I) (*5*), protein kinase R (PKR) (*6*), melanoma differentiation-associated protein 5 (MDA5) (*7*) and other dsRNA-binding proteins to trigger innate immune responses (*8*). However, endogenous RNAs also form double-stranded structures essential for their normal functions (*9*), raising a fundamental question of how cells avoid inappropriate immune recognition of self dsRNA.

RNA modifications can contribute to this discrimination between endogenous and pathogen-derived dsRNA. In mammals, adenosine deaminase acting on RNA 1 (ADAR1) converts adenosine to inosine (A-to-I) in endogenous dsRNA to destabilize base-pairing, thereby preventing activation of the MDA5 immune sensor (*10*), demonstrating that the modification state of endogenous dsRNA can determine its immunogenicity.

Pseudouridylation, the conversion of uridine to pseudouridine (Ψ), is the most abundant RNA modification processes in living organisms and occurs in ribosomal RNAs (rRNAs), transfer RNAs (tRNAs), and other non-coding RNAs (ncRNAs), as well as messenger RNAs (mRNAs) (*11, 12*). Transcriptome-wide studies revealed that Ψ in endogenous mRNAs can influence their structure, stability, and translation (*13–16*). Moreover, studies using synthetic RNAs showed that incorporation of Ψ suppresses TLR-mediated immune recognition while enhancing mRNA stability and translation (*17, 18*), a property that has been exploited in the development of therapeutic mRNAs and mRNA vaccines (*19*). More recently, the molecular basis of this immune evasion was shown to involve impaired processing of Ψ-containing RNA, which limits recognition by TLR7 and TLR8 (*20*). However, whether pseudouridylation similarly protects endogenous mRNAs from immune recognition remains unknown. Key questions include how mRNAs are selected for pseudouridylation, which pseudouridine synthase modifies them, whether pseudouridylation changes during immune activation, and how Ψ-deficient RNAs are sensed.

By studying pattern-triggered immunity (PTI), the first layer of plant immunity mediated by cell-surface pattern-recognition receptors (PRRs) (*21*), we uncovered a role for dynamic mRNA pseudouridylation in controlling immune recognition of endogenous dsRNA. We identified TRUB2 as a major Ψ synthase that preferentially modifies dsRNA regions in endogenous mRNAs and found that PTI rapidly reduces pseudouridylation of these regions by redirecting TRUB2 to nuclear transcriptional complexes, where it promotes defense-gene expression. Consistent with TRUB2’s dual functions, *trub2* mutants developed autoimmunity, whereas transient TRUB2 depletion during PTI impaired immune activation. We also identified the TIR domain-containing immune receptor RLM3 as a sensor of Ψ-free dsRNA, and the loss of *RLM3* suppressed *trub2* autoimmunity and compromised PTI, linking dynamic pseudouridylation to the balance between immune tolerance and activation.

## Results

### mRNA pseudouridylation is enriched in dsRNA regions and is globally reduced during PTI

To investigate the dynamics of mRNA pseudouridylation during PTI in *Arabidopsis*, we performed the transcriptome-wide Ψ profiling using Bisulfite-Induced Deletion Sequencing (BID-seq) (*22*) in seedlings treated with either mock or the microbe-associated molecular pattern (MAMP) elf18, an 18-amino-acid N-terminal epitope of bacterial elongation factor Tu (*23*). Because Ψ is highly abundant in rRNA and tRNA, we performed two rounds of poly(A) enrichment to specifically profile mRNA pseudouridylation. Across the two treatment conditions in the wild-type (WT) background, we identified a total of 2755 Ψ sites in 2065 transcripts (Fig. 1A, and table S1).

**Fig. 1.**
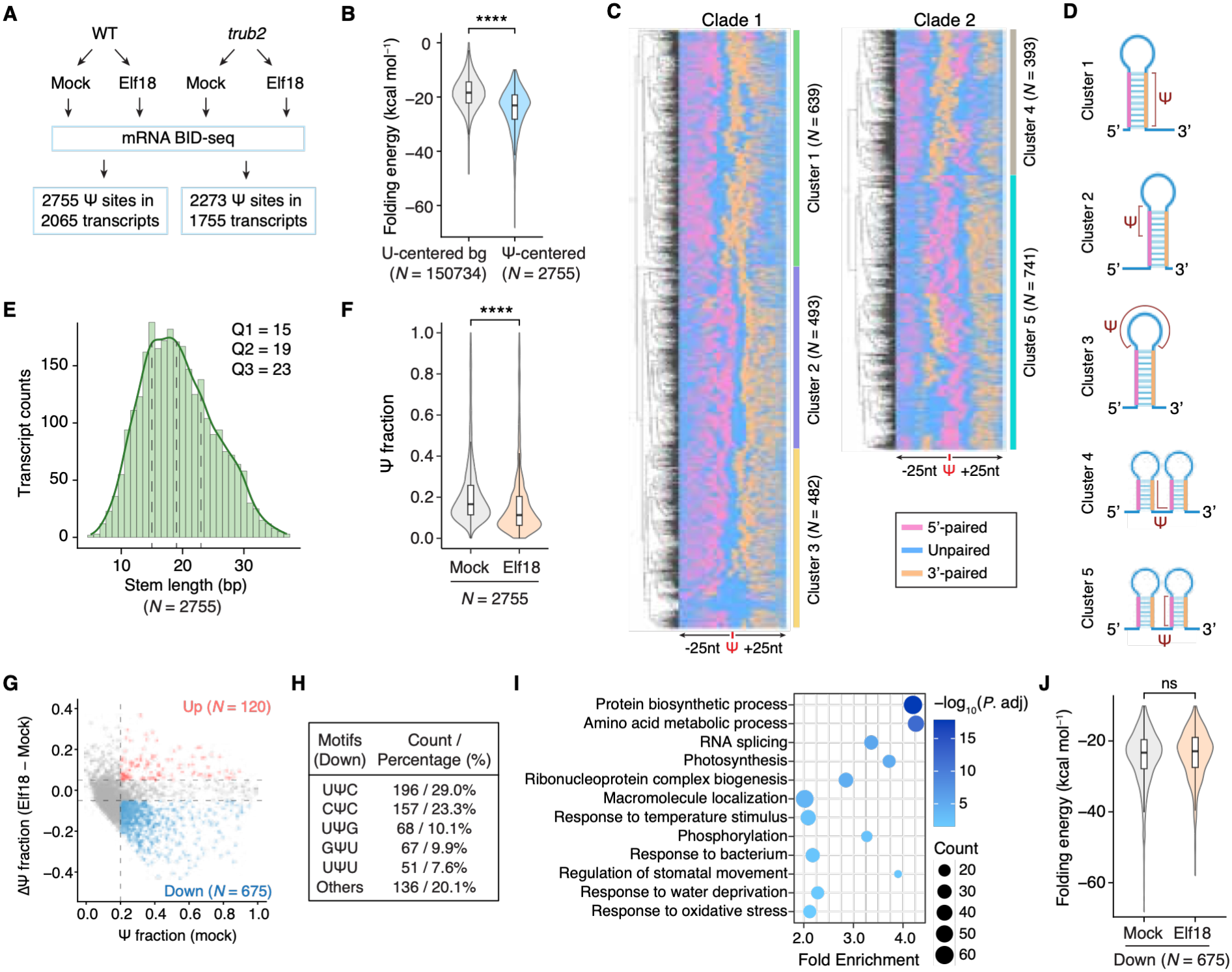
Ψ-site features and dynamics during PTI. (A) Workflow for global pseudouridine profiling using BID-seq. (B) Violin plot comparing the folding energies of 101-nt windows centered on Ψ sites (Ψ-centered) with those centered on U sites across all transcripts as a background (U-centered bg) based on the SHAPE-MaP dataset of *in planta* RNA secondary structures generated under matching conditions (*27*). (C) Heatmap of RNA structural patterns in the ± 25 nt regions flanking Ψ sites, clustered hierarchically by structural similarity. The two major branches of the hierarchical clustering tree are shown separately as Clades 1 and 2. Each row represents an RNA structure, and each column represents a nucleotide position. Colors indicate the base-pairing status: nucleotides on the 5’-side of the hairpin (pink), unpaired nucleotides (blue), and nucleotides on the 3’-side of the hairpin (orange). (D) Representative RNA-folding patterns for the five clusters identified in (C). (E) Distribution of the longest hairpin stem lengths among RNA structures derived from 101-nt windows centered on 2755 Ψ sites. Grey dashed lines indicate the first quartile (Q1), median (Q2), and third quartile (Q3). (F) Violin plot comparing pseudouridylation levels (fractions) at the 2755 Ψ sites between mock- and elf18-treated samples. (G) Scatter plot showing changes in Ψ fractions following elf18 treatment. Ψ sites with increased and decreased fractions are colored in red and blue, respectively. (H) Top target sequence motifs flanking the 675 elf18-reduced Ψ sites. (I) GO enrichment analysis for biological processes of the transcripts containing the 675 sites. (J) Violin plot comparing RNA folding energies of 101-nt windows centered on the 675 Ψ sites under mock- and elf18-treated conditions. For (B), (F), and (J), boxes indicate interquartile range (IQR), center lines indicate the median values, and whiskers extend to 1.5 × IQR. *P* values were calculated by two-tailed Mann-Whitney tests. \*\*\*\**P* < 0.0001, ns, not significant.

Consistent with the global Ψ landscape reported in humans (*13, 22, 24*), yeast (*13*), and plants (*25*), Ψ sites were predominantly located within the coding regions of transcripts (fig. S1, A and B) with most modified transcripts containing only one Ψ site. These transcripts are involved in diverse biological processes, including protein biosynthesis, metabolism, and photosynthesis (fig. S1C). To explore the relationship between Ψ with mRNA stability and translation, we analyzed our previously generated mRNA decay (*26*) and Ribo-seq (*27*) datasets from *Arabidopsis* seedlings grown and treated under identical conditions as those used for BID-seq in this study. We found that Ψ-containing transcripts exhibited significantly longer half-lives than other transcripts (fig. S1, D and E), and those with high translational efficiency (TE) exhibited higher Ψ fractions than those with low TE (fig. S1F), in agreement with previous studies showing that incorporation of Ψ enhances the stability and translation of synthetic mRNAs (*18, 28*). Next, we asked whether Ψ is associated with any intrinsic mRNA features. Analysis of the sequences flanking Ψ sites revealed that the most enriched motifs were CΨC, UΨC, and UΨG (fig. S1G), consistent with a recent cross-tissue Ψ atlas encompassing four plant species (*25*).

We next asked whether, in addition to target consensus sequences, Ψ is associated with specific mRNA structural features. To address this, we integrated our previously generated *in planta* RNA structurome data (*27*) obtained using Selective 2’-Hydroxyl Acylation analyzed by Primer Extension and Mutational Profiling (SHAPE-MaP) in *Arabidopsis* seedlings, grown and treated under the same conditions as used for BID-seq in this study. By scanning all Ψ-containing transcripts using 101-nt windows centered on Ψ-sites, we observed significantly lower folding energies than those obtained from a background transcriptome-wide scan using 101-nt windows centered on uridines (Fig. 1B), indicating that pseudouridylation preferentially occurs in highly base-paired mRNA regions. A similar pattern was observed using 51-nt windows (fig. S1H), further supporting this structural preference independent of the window size examined.

To further dissect the structural features of Ψ-flanking regions, we performed clustering analysis on their secondary structures based on our *in planta* SHAPE-MaP data (*27*). We found that the majority of Ψ sites resided within long hairpin structures that could be classified into five major clusters (Fig. 1, C and D). In these clusters, Ψ was positioned on the 3’ arm (Cluster 1) or 5’ arm (Cluster 2) of a stem, within the loop region (Cluster 3), on the 3’ arm of the left stem or in the linker between two adjacent stem-loops (Cluster 4), or on the 5’ arm of the right stem (Cluster 5) (Fig. 1D). The associated stems were consistently long, with interquartile lengths ranging from 15 to 23 bp (Q1 to Q3, Fig. 1E, fig. S1, I and J).

More strikingly, when mock- and elf18-treated samples were compared, we found that PTI induction triggered a global reduction in mRNA Ψ levels (Fig. 1F). Specifically, among the 1076 Ψ sites with medium-to-high modification fractions (Ψ fraction ≥ 0.2) under the mock condition, 675 exhibited notably decreased Ψ levels, whereas only 120 showed increased modification following elf18 treatment (Fig. 1G). These 675 Ψ-depleted sites were enriched for the UΨC and CΨC sequence motifs (Fig. 1H) and their corresponding transcripts were enriched for biological processes related to gene expression, metabolism, photosynthesis, and stress responses (Fig. 1I). Notably, folding energies of the 101-nt regions flanking the 675 Ψ-depleted sites did not change significantly following elf18 treatment (Fig. 1J), suggesting that the PTI-induced reduction in Ψ levels were unlikely to have been driven by changes in RNA secondary structures.

### The major mRNA Ψ writer TRUB2 plays dual roles in basal immunity and PTI

We next investigated the mechanism underlying the global reduction in mRNA Ψ levels during PTI. Because pseudouridylation is not known to be enzymatically reversable, we hypothesized that changes in Ψ synthase (i.e., Ψ writer) activity and/or localization are the most likely drivers of this immune-associated remodeling. In mammals, the major mRNA Ψ writer TruB pseudouridine synthase family member 1 (TRUB1) preferentially modifies the UΨC motif and requires its substrate mRNAs to have hairpin structures for efficient pseudouridylation (*22, 24, 29, 30*). We therefore asked whether TRUB1 is evolutionally conserved in plants, and if so, whether it mediates mRNA pseudouridylation and the PTI-associated global reduction in Ψ levels.

Reciprocal BLAST analysis (*31*) identified *Arabidopsis* TRUB2 as the closest TRUB1 ortholog, sharing conserved catalytic aspartate (D) and the predicted mRNA substrate-binding pocket with its homologs in humans and *E. coli* (Fig. 2, A and B, fig. S2A). Consistent with a major role in mRNA pseudouridylation, BID-seq analysis of the *trub2* knockout (KO) mutant, performed in parallel to the WT samples, identified a total of 2273 Ψ sites in 1755 transcripts, all of which were also detected in WT (Fig. 1A). Among these modification sites, 239 and 340 exhibit strong and weak dependence on TRUB2, respectively (Fig. 2C). Notably, Ψ levels at many TRUB2-dependent sites were reduced but not completely abolished in the *trub2* KO mutant, suggesting that these sites can also be modified by additional Ψ synthases. TRUB2-dependent Ψ sites were strongly enriched for the UΨC motif (Fig. 2D), supporting the conservation of the TRUB family substrate specificity across kingdoms. Strikingly, elf18-associated Ψ-depleted sites extensively overlapped with TRUB2-dependent Ψ-sites (Fig. 2E), implicating TRUB2 as the major contributor of the PTI-triggered global reduction in mRNA Ψ levels. One of the TRUB2-dependent transcripts was *FLAGELLIN-SENSING 2* (*FLS2*) mRNA, which encodes a PRR receptor for flg22 (*32*), a 22-amino acid N-terminus epitope of bacterial flagellin. Pseudouridylation at the nucleotide 846 (Ψ846), located within a long double-stranded RNA region (Fig. 2F), was largely reduced after elf18 treatment in WT plants but remained constitutively low in the *trub2* mutant (fig. S2B).

**Fig. 2.**
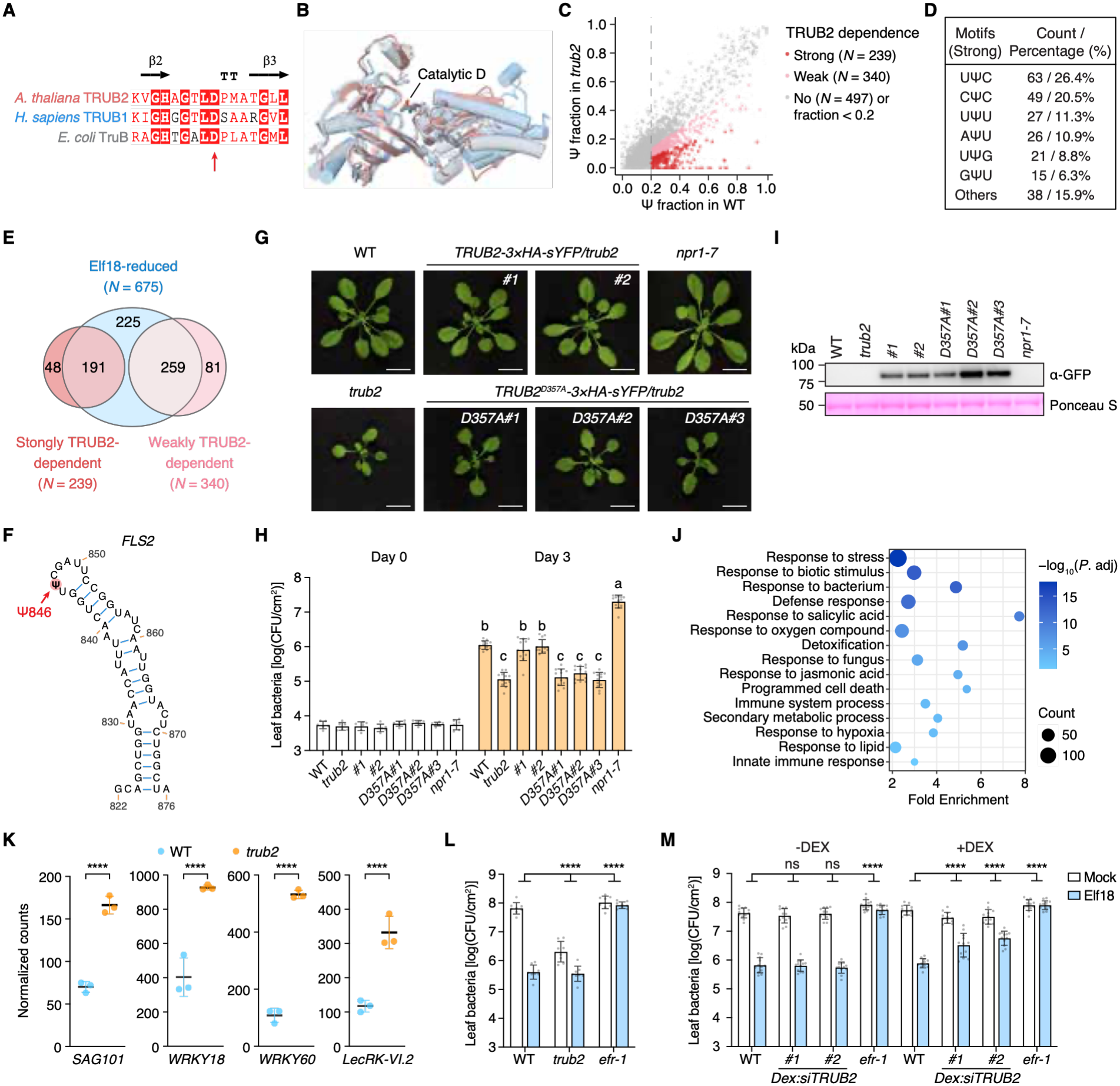
TRUB2 is a major mRNA Ψ writer regulating basal immunity and PTI. (A and B) Sequence alignment surrounding the conserved catalytic D (A) and structural superposition of the AlphaFold-predicted (*76*) dsRNA-binding pocket (B) of *Arabidopsis* TRUB2 (residues 301-540) with those of its homologs from *E. coli* (TRUB, PDB: 1K8W (*77*)) and human (TRUB1, PDB: 8jfx (*78*)). The sequence alignment in (A) is extracted from the comprehensive alignment of 21 species (fig. S2A), and the aligned catalytic D residues are indicated by an arrow. (C) Scatter plot showing fractions of Ψ sites in WT and the *trub2* mutant. Ψ sites with moderate to high fractions (≥ 0.2) were further grouped as strongly TRUB2-dependent (Strong), weakly TRUB2-dependent (Weak) or TRUB2-independent (No) based on comparisons between WT and *trub2* (see Materials and Methods). (D) Top sequence motifs flanking the strongly TRUB2-dependent Ψ sites. (E) Venn diagram showing the overlap between elf18-associated Ψ-depleted sites (elf18-reduced) with TRUB2-dependent Ψ sites. (F) RNA structure surrounding the Ψ site in the *FLS2* transcript encoding the immune receptor for flagellin. (G) Morphology of 4-week-old *trub2* and its transgenic lines expressing WT TRUB2 (*#1* and *#2*) or the catalytic-inactive TRUB2^D357A^ (*D357A#1*, *D357A#2*, and *D357A#3*) variant, each tagged with 3×HA and sYFP at the C-terminal. Scale bar, 2 cm. (H) Enhanced disease susceptibility assay of the genotypes shown in (G) following challenge with *Psm* ES4326. Bacterial growth was measured 0 and 3 days post inoculation (dpi). CFU, colony forming unit. Data are shown as mean ± SD. Different lowercase letters indicate significant differences between groups by ordinary one-way ANOVA with Tukey’s post hoc test (α = 0.05). The experiment was repeated three times with similar results. (I) Western blotting analysis of transgene-encoded protein levels in the genotypes shown in (G and H) using an anti-GFP antibody. (J) GO enrichment analysis for biological processes of the 763 transcripts significantly upregulated in the *trub2* mutant compared to WT under the mock condition. (K) Representative transcripts from (J). Data are shown as mean ± SD. Adjusted *P* values were obtained from the DESeq2 results calculated using the Wald test (*68*). ****Adjusted *P* < 0.0001. (L and M) Elf18-induced protection against *Psm* ES4326 in WT plants, the elf18-receptor mutant *efr-1,* and the *trub2* mutant (L), and in dexamethasone (DEX)-inducible *TRUB2-*silencing lines (*DEX:siTRUB2*) (M). For (L), leaves were pre-treated with mock or 1 μM elf18 1 day prior to inoculation with *Psm*. Bacterial growth was measured 2 dpi. For (M), two independent transformants of the *DEX:siTRUB2* silencing lines (*#1* and *#2*) were treated with H_2_O or 50 µM DEX one day prior to mock or elf18 treatment. *Psm* inoculation and bacterial-growth measurements was performed as in (L). Data are shown as mean ± SD. *P* values were calculated by two-way ANOVA. \*\*\*\**P* < 0.0001, ns, not significant. The experiment was repeated at least three times with similar results.

Next, we investigated the biological consequences of the PTI-triggered reduction in mRNA pseudouridylation. Under normal growth conditions, the *trub2* KO mutant exhibited dwarfism and autoimmune phenotypes compared with the WT plants, as indicated by its smaller stature (Fig. 2G) and significantly reduced growth of the bacterial pathogen *Pseudomonas syringae* pv*. maculicola* ES4326 (*Psm* ES4326) three days post-inoculation (Fig. 2H). To determine whether these phenotypes resulted from the loss of pseudouridylation, we expressed WT TRUB2 or a catalytically inactive TRUB2 variant, in which the conserved aspartate was replaced by alanine (D357A), in the *trub2* KO mutant background. We found that, when expressed at similar levels (Fig. 2I), WT TRUB2 fully rescued the growth and autoimmune phenotypes of *trub2*, while the catalytic-dead mutant failed to rescue either mutant phenotype (Fig. 2, G and H). These findings indicate that TRUB2-mediated pseudouridylation is essential for maintaining plant growth and immune quiescence under normal conditions. Consistent with *trub2*’s autoimmune phenotype, transcriptomic analysis revealed 763 transcripts constitutively up-regulated in the mutant compared with WT plants, which were significantly enriched for defense-associated processes (Fig. 2J, fig. S2C), with some known immune transcripts highly induced in the *trub2* mutant (Fig. 2K).

To further characterize the role of TRUB2 during PTI, we performed bacterial infection assay with *Psm* ES4326 in WT and *trub2* KO plants pretreated with mock solution or elf18. As the negative control, we included the elf18 receptor mutant, *efr-1* (*33*). Consistent with its autoimmune phenotype, the *trub2* KO mutant displayed higher basal resistance to *Psm* ES4326 than WT plants under the mock condition and reduced responsiveness to elf18-induced resistance (Fig. 2L). These data indicate that TRUB2 maintains immune quiescence by pseudouridylating endogenous dsRNAs and protecting them from immune recognition.

To minimize the pleiotropic effects of the *trub2* KO mutation on plant growth and development, we generated inducible knockdown lines, *Dex:siTRUB2,* in which the *TRUB2* expression can be transiently silenced by artificial microRNAs (amiRNA) upon dexamethasone (DEX) treatment (*34*) (fig. S2D). Surprisingly, transient TRUB2 knockdown during PTI induction substantially compromised the elf18-induced resistance to *Psm* ES4326 (Fig. 2M), indicating that TRUB2 promotes PTI, in addition to its role in inhibiting autoimmunity in the absence of immune challenge.

### PTI-induced TRUB2 phosphorylation promotes its nuclear condensation and immune gene transcription

The dual roles of TRUB2 in maintaining immune tolerance and activating PTI, together with the TRUB2-dependent reduction in mRNA pseudouridylation upon PTI induction, suggest that this enzyme is dynamically regulated. To investigate how TRUB2 is regulated during PTI, we started with predicting its subcellular localization using LOCALIZER (*35*). TRUB2 was predicted to localize in the nucleus based on the nuclear localization sequence (NLS), in the chloroplasts through a chloroplast transit peptide (cTP), and in the mitochondria via a mitochondrial transit peptide (mTP) lies entirely within the cTP (Fig. 3A).

**Fig. 3.**
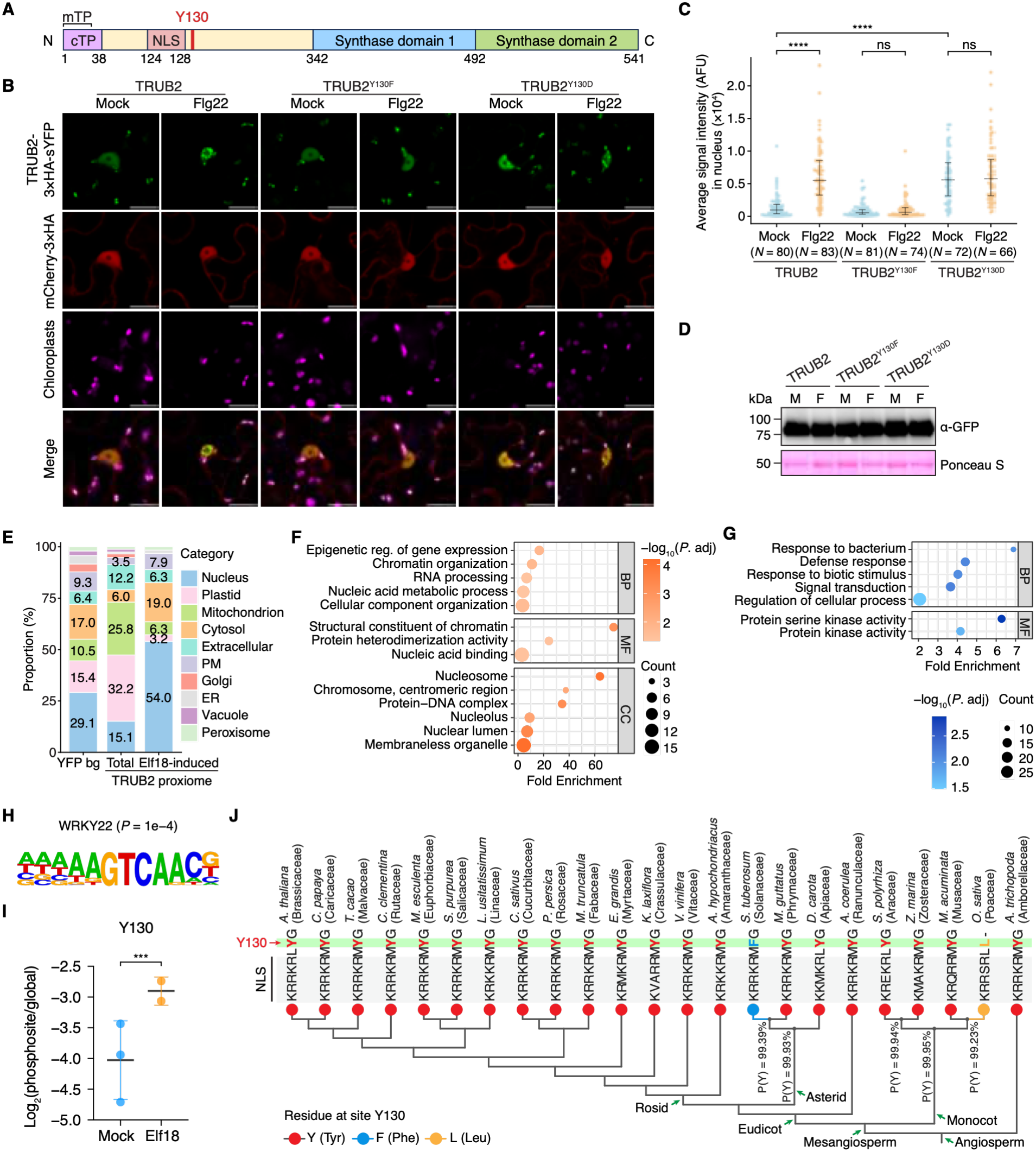
PTI-induced TRUB2 phosphorylation promotes chromatin-association and immune gene transcription. (A) Schematic of the TRUB2 protein with predicted chloroplast transit peptide (cTP), mitochondrial transit peptide (mTP), nuclear localization signal (NLS), and two conserved pseudouridine synthase domains. Numbers below represent amino acid positions. The conserved Y130 residue is labeled in red. (B) Subcellular localization of WT TRUB2, phospho-dead (TRUB2^Y130F^), and phospho-mimic (TRUB2^Y130D^) variants in *N. benthamiana* under mock and PTI treatment. Leaves were co-infiltrated with *Agrobacterium* strains carrying indicated TRUB2 variants C-terminally tagged with 3×HA and sYFP and the nucleus/cytoplasm marker mCherry-3×HA. After 48 hours of incubation, mock and flg22 treatments were performed in different regions of the same leaf. Scale bar, 20 μm. (C) Quantification of average nuclear sYFP signal intensity from (B). Each dot represents one nucleus and the total number of nuclei analyzed is indicated below each group. Horizontal lines indicate the Q1, median, and Q3, with vertical lines spanning the interquartile range. *P* values were calculated by two-tailed Mann-Whitney tests. \*\*\*\**P* < 0.0001, ns, not significant. (D) Western blotting analysis of the TRUB2 variants shown in (B and C) using an anti-GFP antibody. (E) Stacked bar plot showing the subcellular localization of proteins identified by TurboID in the background YFP-proxiome (YFP-bg), the total TRUB2-proxiome (Total), and the elf18-induced TRUB2-proxiome (Elf18-induced). (F) GO enrichment analysis of the elf18-induced TRUB2-proximal proteins for biological process (BP), molecular function (MF), and cellular compartment (CC) terms. (G) GO enrichment analysis for the BP and MF of the 80 elf18-induced TRUB2-regulated transcripts. (H) WRKY22 binding motif identified by HOMER (*69*) enrichment analysis of promoter regions (1 kb upstream of the start codon) of elf18-induced, TRUB2-regulated transcripts. (I) Phosphorylation dynamics of TRUB2 at Y130 in *Arabidopsis* under mock conditions or 15 min after elf18 treatment. Data are shown as mean ± SD. *P* value is obtained from limma empirical Bayes statistics (*79*). \*\*\**P* < 0.001. (J) Ancestral reconstruction of the amino acid corresponding to Y130 of *Arabidopsis* TRUB2 across its homologs in representative Angiosperms species. The sequence surrounding the Y130-aligned position is shown above the phylogeny, with the Y130-aligned position highlighted in green and the NLS region in grey. Colored circles (red, blue, and orange) indicate the residue aligned with TRUB2 Y130 in proteins from representative species. Values at ancestral nodes indicate the posterior probability of Y at the reconstructed position and are shown only when the probability is less than 100%; unlabeled nodes indicate 100% probability.

To test these predictions, we transiently expressed the full-length WT TRUB2 fused at its C-terminus with a triple hemagglutinin epitope tag and a super yellow fluorescent protein (TRUB2-3×HA-sYFP) in *Nicotiana benthamiana* (*N. benthamiana*). We detected fluorescence signals in a subset of nuclei and in chloroplasts, as determined using subcellular markers and chlorophyll autofluorescence (Fig. 3B), whereas mitochondrial signals were too weak to be detected. We next examined whether PTI induction alters TRUB2 subcellular localization. Because *N. benthamiana* lacks the elf18 receptor EFR, we used flg22 to induce PTI (*36*), with mock and flg22 treatments performed on the same leaf transiently expressing TRUB2-3×HA-sYFP. Strikingly, flg22 treatment markedly increased nuclear TRUB2-3×HA-sYFP fluorescence, which appeared as biomolecular condensates (Fig. 3, B and C), without altering total protein abundance (Fig. 3D). These results indicate that PTI induction promotes TRUB2 nuclear condensate formation.

To elucidate the function of TRUB2 during PTI, we generated an *Arabidopsis* transgenic line expressing a functional TRUB2-3×HA-TurboID fusion in the *trub2* KO background. We used this line for TurboID-based proximity labeling (*37–39*) by simultaneously treating plants with biotin and either mock or elf18 for 1 hour to label proteins in immediate vicinity to TRUB2 within the cell (i.e., the TRUB2 proxiome) (fig. S3A, table S2). As a background control, we analyzed a transgenic 2×YFP-TurboID line grown and treated under identical conditions. Principal Component Analysis (PCA) (*40*) showed a clear separation between TRUB2-TurboID and YFP-TurboID samples (fig. S3B) and TRUB2 was among the most abundant proteins detected in the TRUB2-TurboID samples (fig. S3C), supporting the quality and reproducibility of the dataset.

Using label free quantification (LFQ), we identified 2583 proteins as the TRUB2 proxiome (fig. S3, D to H). These proteins were assigned by Subcellular Localization database for *Arabidopsis* proteins version 5 (SUBA5) (*41*) to predominantly localize to plastids, mitochondria, and the nucleus (Fig. 3E), consistent with the predicted subcellular localizations of TRUB2 and our transient localization analyses for TRUB2 in *N. benthamiana*. Notably, mRNA-related functions were enriched among TRUB2-proximal proteins in the nucleus, plastids, and mitochondria (fig. S3, I to K), respectively, further supporting the role of TRUB2 in mRNA pseudouridylation and processing in these cellular compartments. After 1 hour of elf18 treatment, most TRUB2 proximal proteins remained unchanged, while 63 proteins showed significantly increased proximity to TRUB2 (fig. S3, F and G). Strikingly, 54% of these PTI-enhanced proximal proteins localize in the nucleus (Fig. 3E), consistent with the nuclear condensate accumulation of TRUB2 in response to PTI induction. Gene Ontology (GO) enrichment analysis (*42*) showed that these nuclear proteins are enriched in transcription regulation, chromatin organization, and RNA processing (Fig. 3F).

The PTI-induced nuclear accumulation and condensation of TRUB2 (Fig. 3, B and C), its increased proximity to transcriptional and chromatin-associated proteins (Fig. 3F), and the compromised PTI response following transient TRUB2 knockdown in the *Dex:siTRUB2* lines (Fig. 2M) led us to hypothesize that nuclear TRUB2 positively regulates defense-gene transcription during PTI. To test this hypothesis, we performed RNA-seq and identified 80 transcripts that were significantly induced 1 hour after elf18 treatment in WT plants but showed reduced induction in both the *trub2* KO mutant and the inducible silencing line *Dex:siTRUB2.* These genes were enriched in defense-related GO biological processes (BP) and encode proteins with molecular functions (MF) related to protein kinases (Fig. 3G). Motif analysis of their promoter regions revealed significant enrichment of the WRKY transcription factor (TF)-binding *cis*-elements, particularly those recognized by WRKY22 (Fig. 3H, fig. S3L).

We next investigated the mechanism underlying TRUB2 nuclear accumulation and condensation during PTI. Quantitative phosphoproteomic analysis conducted under the same mock and elf18-treatment conditions revealed that tyrosine 130 (Y130) of TRUB2, located immediately adjacent to its NLS, was strongly phosphorylated within 15 minutes of elf18 treatment (Fig. 3I, table S3). To test whether phosphorylation of Y130 is required for TRUB2 nuclear accumulation and condensation during PTI, we constructed phospho-dead (TRUB2^Y130F^-3×HA-sYFP) and phospho-mimic (TRUB2^Y130D^-3×HA-sYFP) variants by replacing Y130 with phenylalanine and aspartate, respectively. These variants were transiently expressed in *N. benthamiana* under mock and flg22-treated conditions in parallel with WT TRUB2-3×HA-sYFP (Fig. 3B). Strikingly, the phospho-dead Y130F variant failed to accumulate in the nuclear condensates following the flg22 treatment, whereas the phospho-mimic Y130D variant exhibited significantly enhanced nuclear condensate localization even under the mock condition (Fig. 3B). Moreover, Y130 is highly conserved across Angiosperms, and evolutionary reconstruction indicated with nearly 100% confidence that tyrosine was present at this position in their common ancestors (Fig. 3J, fig. S2A). Together, these results demonstrate that Y130 phosphorylation is a key determinant of TRUB2 nuclear accumulation in the biomolecular condensates during PTI, while the upstream kinase responsible for this regulation remains to be determined.

### RLM3 recognizes Ψ-free dsRNA in autoimmunity and activation of PTI

The autoimmune phenotype of the *trub2* KO mutant (Fig. 2, G and H) and the rapid reduction in Ψ levels following PTI induction in WT plants (Fig. 1, F and G) raised the possibility that Ψ-free endogenous dsRNAs serve as danger signals for immune induction. These observations led us to ask how such signals are sensed and whether their recognition contributes to PTI activation.

To identify the potential sensors for Ψ-free endogenous dsRNAs, we reasoned that such a sensor would likely participate in immune signaling and be in spatial proximity to TRUB2, which preferentially binds and modifies dsRNA substrates (*30*). We therefore searched our TRUB2-TurboID dataset for candidate RNA-binding proteins with nuclear and/or cytoplasmic localization and known or predicted roles in immunity (fig. S4A). This analysis identified 14 candidates, among which Resistance to Leptosphaeria maculans 3 (RLM3) was the only receptor (fig. S4, A and B). RLM3 has been implicated in immunity against necrotrophic fungal pathogens (*43*). It contains an N-terminal TIR domain, a central NB-ARC (nucleotide-binding adaptor shared by APAF-1, certain R gene products, and CED-4) domain, and three C-terminal BREVIS RADIX domains (BRX1-3) separated by two intrinsically disordered regions (IDRs) (Fig. 4A). Unlike canonical plant TIR-NB-LRR immune receptors (TNLs), RLM3 lacks the C-terminal leucine-rich repeats (LRRs).

**Fig. 4.**
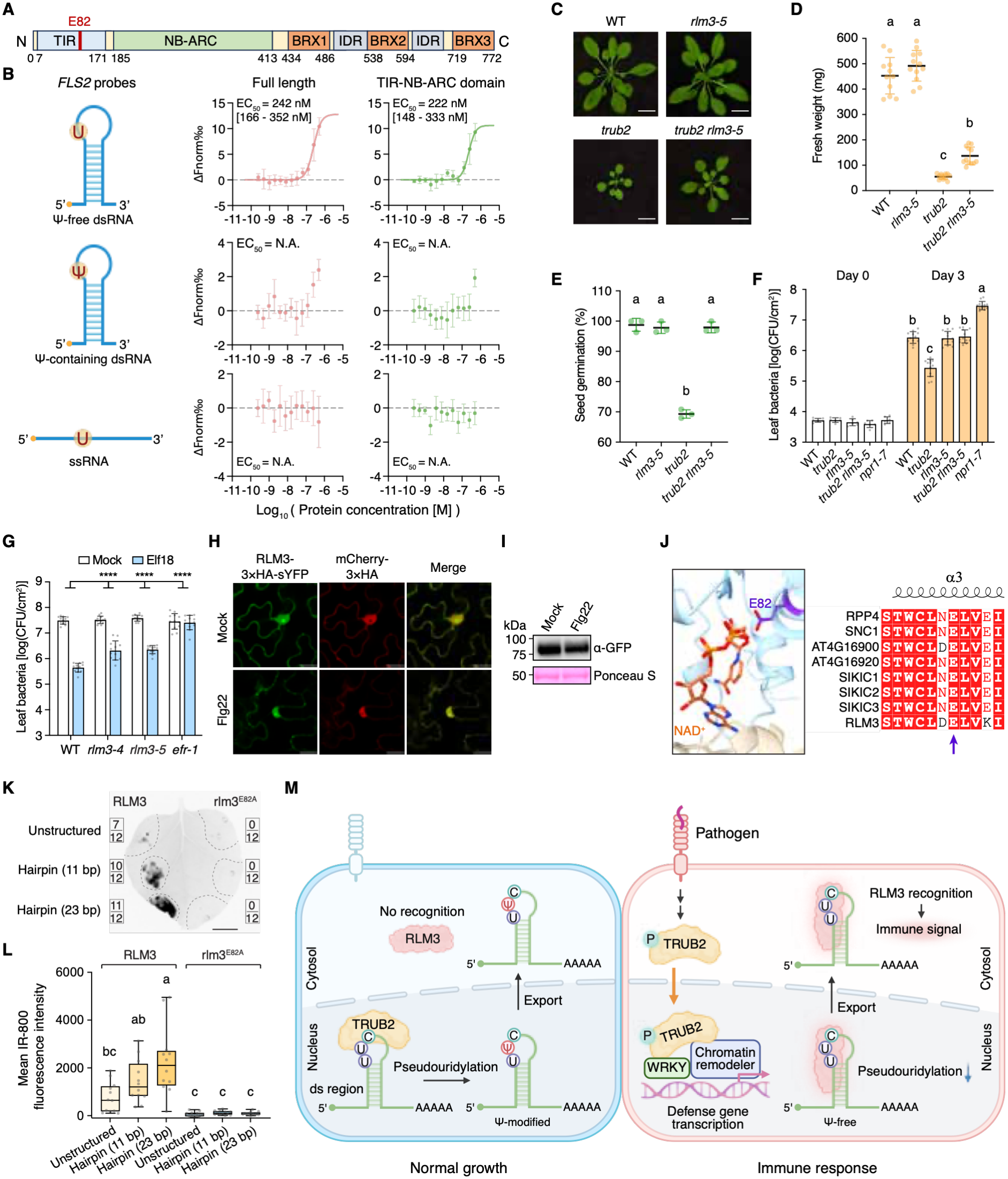
Identification of RLM3 as a sensor for Ψ-free dsRNA. (A) Schematic of the RLM3 protein with the conserved E82 residue labeled in red. Numbers below represent amino acid positions. (B) Microscale thermophoresis (MST) analysis of RLM3-RNA interaction. Full-length and truncated RLM3 proteins were tested with synthesized Cy5-labeled *FLS2* dsRNA probes that lacked Ψ (Ψ-free dsRNA), contained Ψ (Ψ-containing dsRNA), or were heat-denatured to produce ssRNA. Each binding assay was repeated at least six times and ΔFnorm‰ values from all replicates were combined for analysis. Solid curves represent the fitted data using the Hill model and dots and error bars represent mean ± SEM. EC_50_, half-maximal effective concentration; N.A., not available. Values in brackets indicate 95% confidence intervals (CIs). (C) Suppression of the *trub2* dwarfism and autoimmune phenotype in the *trub2 rlm3-5* double mutant. Representative 4.5-week-old WT, *trub2*, *rlm3-5*, and *trub2 rlm3-5 Arabidopsis* plants. Scale bar, 2 cm. (D) Fresh weight of 4.5-week-old plants of the genotypes shown in (C). (E) Seed gemination percentages of the genotypes shown in (C), measured 14 days after sowing. Each replicate contains 25 to 34 seeds per genotype grown on the same plate. (F) Enhanced disease susceptibility assay of the genotypes shown in (C) following challenge with *Psm* ES4326. Bacterial growth was measured at 0 and 3 dpi. CFU, colony forming unit. The experiment was repeated twice with similar results. (G) Elf18-induced protection against *Psm* ES4326 in WT, the elf18-receptor mutant *efr-1,* and two independent *rlm3* mutant lines (*rlm3-4* and *rlm3-5*). Leaves were pretreated with mock or 1 μM elf18 1 day prior to inoculation with *Psm*. Bacterial growth was measured 2 dpi. *P* values were calculated by two-way ANOVA. \*\*\*\**P* < 0.0001. The experiment was repeated twice with similar results. (H) Cellular localization dynamics of RLM3 upon flg22 treatment in *N. benthamiana*. Leaves were co-infiltrated with *Agrobacterium* strains carrying RLM3 tagged with 3×HA and sYFP at C-terminus and the nucleus/cytoplasm marker mCherry-3×HA. After 48 hours of incubation, mock and flg22 treatments were performed in different regions of the same leaf. Scale bar, 20 μm. (I) Western blotting analysis of the RLM3-3×HA-sYFP expression in *N. benthamiana* leaves treated with mock or flg22 shown in (H) using an anti-GFP antibody. (J) Conservation of the E82 residue in RLM3. AlphaFold 3-predicted (*55*) structure shows the predicted ligand-binding pocket containing E82, which may accommodate NAD⁺ or related nucleic acid-derived ligands. The sequence alignment displays the region flanking E82 in RLM3 and its *Arabidopsis* homologs. The full TIR-domain alignment is shown in fig. S4C. The crystal structure of SNC1 TIR domain (PDB: 5TEC (*80*)) was used as the reference for visualization of protein sequence alignment in ESPript 3.0 (*81*). The conserved E residues are indicated by an arrow. (K) Infrared Fluorescence (IR800) visualizing cell death-associated autofluorescence in *N. benthamiana* triggered by transient expression of WT RLM3 and rlm3^E82A^ with or without the presence of dsRNAs. Boxed numbers indicate replicates showing visible cell death/total number of replicates. Scale bar, 2 cm. (L) Quantification of the average cell death-associated autofluorescence. Box plots show the median and interquartile range, with whiskers extending from the minimum to the maximum. (M) Model illustrating how TRUB2 balances self-tolerance and TIR-domain-containing receptor-mediated immune responses through dynamic pseudouridylation of endogenous dsRNA and promotion of defense-gene transcription. For (D), (E), (F), and (G), data are shown as mean ± SD. For (D), (E), (F), and (L), different lowercase letters indicate significant differences between groups by ordinary one-way ANOVA with Tukey’s post hoc test (α = 0.05).

To test whether RLM3 directly binds dsRNA and whether pseudouridylation affects this interaction, we performed microscale thermophoresis (MST) assays (*44*) using the purified full-length and truncated RLM3 expressed in a wheat germ system. We synthesized Cy5-labeled 55-nt dsRNA probes corresponding to the dsRNA-forming region surrounding *FLS2* Ψ846 (Fig. 2F), containing either U (Ψ-free) or Ψ (Ψ-containing) at this site (Fig. 4B). Strikingly, full-length RLM3 bound preferentially to the Ψ-free dsRNA probe, with half-maximal effective concentration (EC_50_) being around 242 nM, but showed no significant binding to the Ψ-containing dsRNA probe or the Ψ-free dsRNA probe after heat denaturation (ssRNA) (Fig. 4B). The truncated variant containing the TIR-NB-ARC domain exhibited the same binding preference, with an EC_50_ around 222 nM for Ψ-free dsRNA, suggesting that the TIR-NB-ARC domain is sufficient for RLM3 to distinguish Ψ-free from pseudouridylated dsRNA.

To test our hypothesis that RLM3 senses Ψ-free endogenous dsRNA *in planta*, we generated the *trub2 rlm3-5* double mutants. While the *rlm3-5* mutant alone displayed a WT-like morphology, it only partially rescued the dwarf phenotype of *trub2* in the double mutant (Fig. 4, C and D). In contrast, the *trub2 rlm3-5* double mutant fully rescued the seed germination defect of *trub2* (Fig. 4E) and its autoimmune phenotype (Fig. 4F). These results identify RLM3 as a major sensor of the Ψ-free endogenous dsRNA that drives autoimmunity in the *trub2* mutant. The residual growth defect in the *trub2 rlm3-5* double mutant suggests that, in addition to those dsRNAs involved in autoimmunity, TRUB2 modifies other dsRNAs that contribute to growth, potentially including those localized in chloroplasts and mitochondria.

Next, we asked whether RLM3 also contributes to the activation of PTI. Because PTI induces a marked reduction in mRNA Ψ levels as TRUB2 is redirected toward defense-gene transcription in the nucleus (Fig. 3F), we hypothesized that RLM3 contributes to PTI by detecting Ψ-free dsRNA and generating immune signals. Consistent with this hypothesis, upon PTI induction with elf18, the *rlm3* mutants exhibited partially compromised responses, as indicated by the higher bacterial growth relative to WT plants (Fig. 4G). We next examined the dynamics of RLM3 during PTI by transiently expressing RLM3-3×HA-sYFP in *N. benthamiana*, followed by a mock or flg22 treatment. We found that PTI induction triggered the formation of RLM3-3×HA-sYFP biomolecular condensates in both the cytoplasm and nucleus, accompanied by rapid movement of the condensates between these compartments (Fig. 4H and movie S1), while total RLM3 protein abundance remained unchanged (Fig. 4I). The formation of RLM3 condensates is consistent with a previous report showing that substrate binding by TIR-domain-containing proteins induces condensate formation during plant immune activation (*45*).

TIR-domain-containing proteins participate in immune responses across all domains of life (*46, 47*). Upon activation, plant TNLs and TIR-only proteins can exhibit multiple enzymatic activities, including NAD^+^ hydrolysis upon oligomerization and DNA/RNA nuclease activity coupled with 2’, 3’-cAMP/cGMP (2’,3’-cyclic adenosine/guanosine monophosphate) synthesis upon filament formation, both of which require a conserved catalytic glutamate (*48–53*). Sequence alignment of the TIR domain in RLM3 with those of its closest homologs in the same branch of the gene family tree (*54*) revealed a highly conserved glutamate (E82), which is within the catalytic site of the TIR domain predicted by AlphaFold 3 (*55*) (Fig. 4J, fig. S4C). To demonstrate whether the immune-deficient phenotype of *rlm3* results from impaired recognition of Ψ-free dsRNA and consequently reduced immune-signal production, we transiently overexpressed *RLM3* or the catalytic-defective *rlm3^E82A^* variant in *N. benthamiana* with previously described firefly luciferase (FLUC) constructs containing either an unstructured region, a short hairpin (11 bp), or a long hairpin (23 bp) in its 5’ leader sequence (*27*). RLM3 overexpression induced programmed cell death (PCD), as indicated by the autofluorescence associated with NLR-triggered immune responses (Fig. 4, K and L). The intensity of the PCD response depended on both the presence and the length of the dsRNA instead of the *FLUC* transcript or the RLM3 protein levels (fig. S4, D and E). In contrast, overexpression of the *rlm3^E82A^* mutant produced no detectable cell death response. Together, these findings support a role for RLM3 as a sensor of Ψ-free dsRNA that triggers autoimmunity and promotes PTI activation.

## Discussion

Through this study, we discovered that TRUB2 is a major pseudouridine synthase that preferentially modifies double-stranded regions of mRNAs. This modification protects endogenous dsRNA from being recognized by the TIR-domain-containing immune receptor RLM3, thereby maintaining immune quiescence under basal conditions (Fig. 4M). Upon PTI induction, rapid phosphorylation of TRUB2 at Y130 promotes its accumulation in nuclear condensates and association with transcriptional and chromatin regulators, facilitating defense-gene transcription. Concomitantly, the global reduction in mRNA pseudouridylation increases the availability of Ψ-free dsRNA for recognition by RLM3, thereby contributing to immune activation (Fig. 4M).

Identification of the kinase(s) responsible for TRUB2 Y130 phosphorylation may provide an important link between TRUB2-RLM3-mediated RNA surveillance and canonical PTI signaling pathway, in which protein phosphorylation is a central mechanism for activating this first layer of plant defense (*21*). Whether Y130 phosphorylation also affects TRUB2’s enzymatic activity and substrate specificity remains to be determined. The mechanism by which TRUB2 promotes transcription also requires future investigation. One possibility, supported by the TRUB2-TurboID dataset and RNA-seq analysis of WT and *trub2* mutants (Fig. 3, F-H), is that TRUB2 recruits WRKY22 and other transcriptional and chromatin regulators to defense-gene promoters to facilitate transcription. Alternatively, TRUB2 may promote transcription by pseudouridylating small nuclear RNAs (snRNAs), similar to the mammalian pseudouridine synthase PUS7, which modifies 7SK snRNA to regulate RNA polymerase II during transcription elongation (*56*). Whether this transcriptional regulation occurs within the observed TRUB2 condensates remains to be explored.

The PTI-triggered reduction in Ψ levels (Fig. 1, F and G) suggests that the pseudouridylation status of endogenous dsRNAs may determine their immunogenicity, causing Ψ-free dsRNAs to function as danger signals during immune activation. Recognition of these Ψ-free dsRNA regions by RLM3 activates its enzymatic activity to generate nucleotide-based immune signals, although the identities of these signals remain to be determined. A recent TIRome screen covering 148 *Arabidopsis* TIR domains reported no detectable accumulation of 2’cADPR (2’-cyclic adenosine diphosphate ribose) or RFA (ribofuranosyladenosine) upon overexpression of the RLM3 TIR domain in *N. benthamiana* (*57*), raising the possibility that RLM3 produces other metabolites that contribute to PTI instead of effector-triggered immunity mediated by 2’cADPR and RFA.

The molecular basis of how Ψ modification prevents RLM3 recognition remains another important question. Although our SHAPE-MaP analysis revealed no substantial changes in RNA structure surrounding Ψ sites during PTI (Fig. 1J), previous studies have shown that Ψ can alter local base-stacking interactions (*58, 59*), raising the possibility that even a single Ψ, as is the case for most modified mRNAs detected in our BID-seq dataset (table S1), could alter subtle structural or chemical features recognized by RLM3 to diminish its binding. Moreover, because individual RNAs can adopt alternative secondary structures in cells (*9*), the partial Ψ modification observed at many sites may result from TRUB2 preferentially modifying only the subset of RNA molecules with dsRNA conformations, analogous to the stem-loop substrate recognition reported for human TRUB1 (*30*), The same molecules adopting alternative conformations, such as ssRNA, are not recognized by RLM3 (Fig. 4B) and thus may not require Ψ modification to avoid immune activation. The physical proximity of TRUB2 and RLM3 (fig. S4, A and B) may facilitate the spatial and temporal coordination of endogenous dsRNA modification and recognition. Furthermore, other RNA-binding proteins may also bind these unmodified dsRNAs, restricting the pool of Ψ-free dsRNA accessible to RLM3. The complete suppression of *trub2* autoimmunity (Fig. 4F) and the partial impairment of PTI by the loss-of-function *rlm3* mutation (Fig. 4G), strongly support a role for RLM3 in sensing Ψ-free endogenous dsRNAs and contributing to PTI activation. The incomplete PTI defect in *rlm3* indicate that additional TIR-domain-containing immune receptors and/or other RNA sensors may also respond to Ψ-free dsRNAs. Alternatively, RLM3 may function as one component of a broader PTI-activation mechanism. Defining the genetic and biochemical relationships among TRUB2, RLM3, and other PTI-signaling components will help distinguish these possibilities.

It will also be important to determine how the loss of pseudouridylation affects mRNA stability, translation, and other functions during PTI. Although we found that a single mRNA species with a Ψ-free dsRNA region is sufficient to activate RLM3 when co-expressed *in planta* (Fig. 4, K and L), whether TRUB2 also modifies double-stranded regions in ncRNAs, such as small nuclear RNAs (snRNAs) and small nucleolar RNAs (snoRNAs), and how these modifications change during immune responses require future investigation. Moreover, the localization of TRUB2 to chloroplasts and mitochondria (Fig. 3, B and E) and its proximity to organellar RNA-processing proteins (fig. S3, J and K) raise the possibility that TRUB2 also modifies organellar RNAs. Together with the broad subcellular distribution of RLM3, these observations suggest that the dynamic regulation of the TRUB2-dsRNA-RLM3 pathway may represent a broader mechanism of RNA-mediated immune regulation.

Together, our findings reveal how dynamic pseudouridylation protects endogenous dsRNA under basal conditions while allowing Ψ-free dsRNA to transiently accumulate and activate RLM3-dependent immune signaling upon PTI induction. This work establishes a mechanism by which RNA modification is integrated with plant immunity and provides a foundation for how RNA structure and pseudouridylation can be harnessed for basic research and mRNA bioengineering for a broad range of applications.

## Materials and Methods

### Plant growth, treatment with elf18, and transformation

*Arabidopsis thaliana* (*Arabidopsis*) plants were grown in soil or on half-strength Murashige and Skoog (½ MS, Plant Cell Technology) medium containing 0.6% agar (w/v) and 1% sucrose (w/v) under 12h/12h light/dark photoperiod at 22°C and 55% relative humidity. *Nicotiana benthamiana* (*N. benthamiana*) plants were grown in soil under identical environmental conditions and used at four to five weeks of age. For elf18 treatment, seven-day-old *Arabidopsis* seedlings grown on ½ MS plates were transferred to liquid ½ MS medium and incubated for an additional 24 hours. Seedlings were then exposed to water or elf18 for 1 hour. Samples were collected at the indicated time points and processed for subsequent experiments as described below.

Stable transgenic *Arabidopsis* lines were produced by *Agrobacterium tumefaciens*-mediated transformation through floral-dip as previously described (*60*).

### Plasmid construction

Multisite Gateway cloning was performed as described previously (*61*) to generate the expression constructs. The full-length coding sequence of *TRUB2* or *RLM3* without the stop codon was cloned into the pBSDONR p1-p4 vector through the BP reaction (BP clonase, Thermo Scientific) (table S4). The resulting entry clone was recombined via the LR reaction (LR clonase II plus, Thermo Scientific) with a pBSDONR p4r-p3r entry clone carrying a triple hemagglutinin (3×HA) tag and a pBSDONR p3-p2 entry clone carrying either sYFP or TurboID generated in our previous studies (*62*), to produce the expression constructs TRUB2-3×HA-sYFP, RLM3-3×HA-sYFP and TRUB2-3×HA-TurboID in the pEG100 destination vector. The TRUB2 D357A, Y130F, Y130D, and RLM3 E82A mutant variations were constructed through site-directed mutagenesis (table S4). The sequences of all constructs were verified by whole-plasmid sequencing.

### BID-seq library preparation and data analysis

*Arabidopsis* seedlings treated under the mock or elf18 conditions described above were frozen in liquid nitrogen, ground using the Genogrinder (SPEX SamplePrep), and subject to total RNA extraction using the Direct-zol RNA Miniprep Plus Kit (Zymo). Poly(A)^+^ RNA isolation, fragmentation, adapter ligation, bisulfite treatment, reverse transcription, and library construction for BID-seq were performed as described in our previous studies (*22, 25*). All the libraries were pooled and sequenced using Illumina NovaSeq with paired-end 100-bp reads (PE100).

For BID-seq data analysis, rRNA and tRNA reads were removed by alignment to the *Arabidopsis thaliana* rRNA and tRNA reference using Bowtie2 v.2.4.2 (*63*). The remaining reads were aligned to the TAIR10 *Arabidopsis thaliana* reference genome using STAR v.2.7.8a (*64*). Genome sequence and annotation files were obtained from Ensembl Plants release 58 (*65*). Candidate Ψ sites were identified using the published BID-seq workflow (https://github.com/y9c/pseudoU-BIDseq) (*66*). Ψ sites that passed the filtering criteria in either mock- or elf18-treated conditions, or in both, were retained, yielding 2,755 sites.

### RNA-seq library preparation and data analysis

RNA was extracted as described above as in BID-seq and sent to Sailgene (Worcester, MA, USA) for library preparation and Illumina NovaSeq with paired-end 150-bp reads (PE150). rRNA/tRNA removal and reads mapping were processed as described above in BID-seq. Mapped reads were counted using featureCounts (*67*) program embedded in the Subread package v.2.0.3, and differential expression analysis was performed using DESeq2 (*68*) package in R (v4.5.1).

Motif enrichment analysis was performed using HOMER (*69*) within the 1-kb upstream sequences of the elf18-induced TRUB2-regulated transcripts. The 1-kb upstream sequences of all transcripts with RPKM > 1 in the same dataset were used as the background, specified using the -fastaBg option.

### Western blotting assay

Four *Arabidopsis* or *N. benthamiana* leaf discs were collected after indicated treatment, ground into fine powder, and homogenized in 80-120 μL of extraction buffer (see above) at 4°C for 15 min. The lysates were centrifuged and the supernatants were mixed 1:1 (v/v) with 4 × LDS Sample Buffer (NuPAGE™) containing 20% β-mercaptoethanol (Sigma-Aldrich). The samples were loaded on 4-12% NuPAGE Bis-Tris Protein Gels (Invitrogen) and proteins were dry transferred onto the NC membrane. To detect the YFP-tagged proteins, the blot was probed with an anti-GFP primary antibody (Clontech, 632381, 1:3,000) and an anti-mouse-HRP secondary antibody (Abcam, Ab97040, 1:10,000).

### Enhanced disease susceptibility (EDS) and Elf18-induced resistance assays

The EDS experiment was performed as described previously (*26*). Briefly, 4-week-old *Arabidopsis* plants grown in soil were infected with *Pseudomonas syringae* pv. *maculicola* ES4326 (*Psm* ES4326) suspended in 10 mM MgCl_2_ solution. Bacterial growth was measured three days post infection.

Elf18-induced resistance was examined as described previously (*70*). Briefly, three to four-week-old *Arabidopsis* plants grown in soil were infiltrated with water or elf18. After one day, the same leaf was infected with *Psm* ES4326, and bacterial growth was measured two days after infection.

To determine whether the dwarf phenotype of *trub2* affected the observed basal and elf18-induced resistance, *trub2* seeds were either sown simultaneously with the other lines to compare plants of the same chronological age or sown one week earlier to obtain plants with comparable sizes. Both planting schemes yielded similar results and led to the same conclusions.

### Ortholog identification and ancestral sequence reconstruction

TRUB2 orthologs were identified as previously described (*71*). and labeled in the format “species abbreviation_PACID”. Protein sequences from each plant species were retrieved from Phytozome 13 (*72*) and that for human, yeast and *E. coli* were obtained from Uniprot (*73*). Multiple sequence alignment was performed using MAFFT (*74*) implemented in the EMBL-EBI Job Dispatcher sequence analysis tool (*75*) with default parameters.

### Seed germination assay

Seeds collected from the same batch of parental plants were dried for 2 weeks, sterilized, sown on ½ MS medium, and then stratified at 4°C in darkness for 5 days. Each plate contained all lines, with 25 to 34 seeds per line as one replicate. The plates were then placed under a 12h/12h light/dark cycle at 22°C for 2 weeks. Seeds were scored as germinated only if they developed into seedlings; those exhibiting seed-coat rupture alone were scored as non-germinated. Germination percentage was calculated compared to the total number of seeds sown.

### Statistics

Unless specified, data visualization and statistical tests were performed using GraphPad Prism 11 or R (v4.5.1). The figure legends specify whether data are presented as mean ± SD (standard deviation) or mean ± SEM (standard error), as well as the statistical tests used. Asterisks and lower-case letters indicate statistical significance reflecting the *P* values (\**P* < 0.05, \*\**P* < 0.01, \*\*\**P* < 0.001, \*\*\*\**P* < 0.0001; ns, not significant). All experiments were independently repeated at least two times with similar results.

## Notes

### Competing Interest Statement

X.D. is a founder of Upstream Biotechnology Inc. and a member of its scientific advisory board, as well as a scientific advisory board member of Inari Agriculture Inc. C.H. is a scientific founder, a member of the scientific advisory board and equity holder of AllyRNA and a scientific cofounder and equity holder of Accent Therapeutics, Aferna Bio and Ellis Bio.

